# A highly efficient HDR strategy enables precise CRISPR–Cas9 correction of the SLC2A1 p.Arg126Cys variant in patient-derived iPSCs from an individual with GLUT1 deficiency syndrome

**DOI:** 10.64898/2026.12.18.775087

**Authors:** Rekha Tripathi, Weronika Przybala, Swapnil Gupta, Angela Ceballos-Torres, Anna Falk, Sofia Ygberg, Anna Wredenberg, Anna Wedell, Anna Herland, Kulbhushan Sharma

## Abstract

The SLC2A1 c.376C>T (p.Arg126Cys), heterozygous variant is associated with GLUT1 deficiency syndrome. The precise genetic modification of induced pluripotent stem cells (iPSCs) using clustered regularly interspaced short palindromic repeats and CRISPR-associated protein 9 (CRISPR-Cas9) technology has created new opportunities for progress in regenerative medicine and disease modelling. Nevertheless, generating isogenic, single-cell-derived iPSC populations remains a major challenge, particularly following CRISPR-Cas9-mediated genome editing, due to the relatively low efficiency of editing events and the requirement to establish clonally derived cell populations with well-defined genetic characteristics. This challenge is further exacerbated when genetic correction relies on homology-directed repair (HDR) rather than non-homologous end joining (NHEJ), as HDR-mediated editing generally occurs at substantially lower frequencies, making the identification and isolation of correctly edited clones particularly difficult. We corrected the SLC2A1 heterozygous variant using CRISPR-Cas9 in patient-derived iPSCs (G1) and characterized a mutation corrected selected derivative (iG1). Parental Sanger sequencing showed overlapping C and T peaks at the variant site. In a two-guide screen, guide 1 yielded an estimated indel frequency of 49% and a predicted knockout score of 39% and was selected for donor-mediated editing. Pooled sequencing indicated varied scores across donor types, recovery-temperature and enhancer conditions. We compared various conditions to enhance HDR efficiency and report a combination of cold-shock plus HDR enhancer V2 with a single asymmetric PAM-mutated donor as the most efficient combination for HDR-mediated repair in these cells. Both G1 and iG1 expressed OCT4, SOX2 and NANOG, and embryoid-body derivatives from both lines stained for AFP, class III beta-tubulin and smooth muscle actin. These data describe editing at the target locus in pooled cells as well as in pure isolated mutation corrected clone and the phenotype of the selected derivative. Sanger sequencing of iG1 showed the reference C at *SLC2A1* c.376 and the intended substitution in the adjacent PAM. The resulting isogenic iPSC pair provides a model for investigating how the *SLC2A1* p.Arg126Cys variant contributes to GLUT1 deficiency syndrome within a shared genetic background.

## 1. Introduction

The brain relies on glucose transporter 1 (GLUT1) to carry glucose across the blood–brain barrier. [15]. Pathogenic variants in *SLC2A1*, the gene that encodes GLUT1, can restrict glucose delivery to the brain and cause GLUT1 deficiency syndrome (GLUT1DS). Clinical features include seizures, developmental delay and movement disorders, although their onset and severity vary among patients [1]. The *SLC2A1* c.376C>T variant replaces arginine with cysteine at position 126 (p.Arg126Cys). Wong and colleagues showed that this substitution reduced glucose transport in an experimental expression system [2].

Patient-derived induced pluripotent stem cells (iPSCs) retain the genetic background in which a disease-associated variant occurs. Correcting the variant in the same line using CRISPR-Cas9-based editing would provide a closely matched comparison for future studies of GLUT1 function [3]. Previous work in human iPSCs showed that donor design [4] and temperature during recovery [5] can influence homology-directed repair. We screened two guide RNAs in patient-derived G1 iPSCs and compared editing outcomes across donor designs, recovery temperatures and conditions with or without HDR Enhancer V2. We then examined pluripotency markers and differentiation into the three germ layers in G1 and its selected derivative, iG1, and reviewed the identity records for both lines.

## 2. Materials and methods

### 2.1 Ethics approval and consent

Ethical approval for patient fibroblast sampling and experimental studies of patient-derived cells was obtained from the Regional Ethics Committee in Stockholm (Dnr 2008/351-31 and amendment Dnr 2012/1374-32/1). Reprogramming of the patient fibroblasts was covered by the Swedish ethical approval *Reprogrammering av mänskliga celler* (Dnr 2012/208-31/3 and supplement Dnr 2012/856-32).

### 2.2 Cell derivation and culture

iPS Core Facility at Karolinska Institute reprogrammed patient-derived fibroblasts using an mRNA-based method. The facility protocol uses the StemRNA-NM kit with Lipofectamine RNAiMAX, four consecutive daily transfections and manual colony picking. Established colonies were expanded on laminin-521 in Essential 8 medium. Kele *et al*. and Uhlin *et al*. describe related established-cell culture conditions at the facility [6,7]. The G1 editing cultures were maintained on Matrigel in mTeSR medium and passaged with EDTA. Selected reagents are listed in Table S1.

### 2.3 Parental flow cytometry and chromosome analysis

Parental preparations ANH-1-X (G1) and ANH-1-II (G1 clone) were analyzed at passages 5 and 6, respectively. Cells were dissociated with TrypLE Select and washed in staining buffer. The facility protocol specifies approximately 200,000–400,000 cells per staining condition, fixation and permeabilization for 15 minutes at room temperature, and intracellular staining for 15 minutes in the dark. Samples stained for OCT4, SOX2 or NANOG were compared with an unstained control from the same preparation. A CytoFLEX instrument running CytExpert 2.3.0.84 recorded 10,000 events per acquisition before gating. Distributions were evaluated within scatter gate P1. Table S2 lists the documented antibody details.

### 2.4 Parental genotyping and guide selection

Parental DNA was prepared using the Phire Tissue Direct kit (Thermo, F170). Four primer combinations were evaluated, and the G1-F1R2 amplicon was selected for Sanger sequencing (Figure S1 and Table S4). The parental trace was inspected at the variant position (Figure S1B). Two guide RNAs were designed in CRISPOR (https://crispor.gi.ucsc.edu/) against the GRCh38 human reference, taking into account of predicted activity, off-target sites and proximity to the variant [8]. The selected guide was used in combination with an HDR donor template designed to introduce the wild-type sequence while minimising re-cutting of the corrected allele. Various types of HDR templates were designed (Figure 1C). The design maps and oligonucleotide sequences are given in Figure 1B and Table S3.

**Figure 1.**
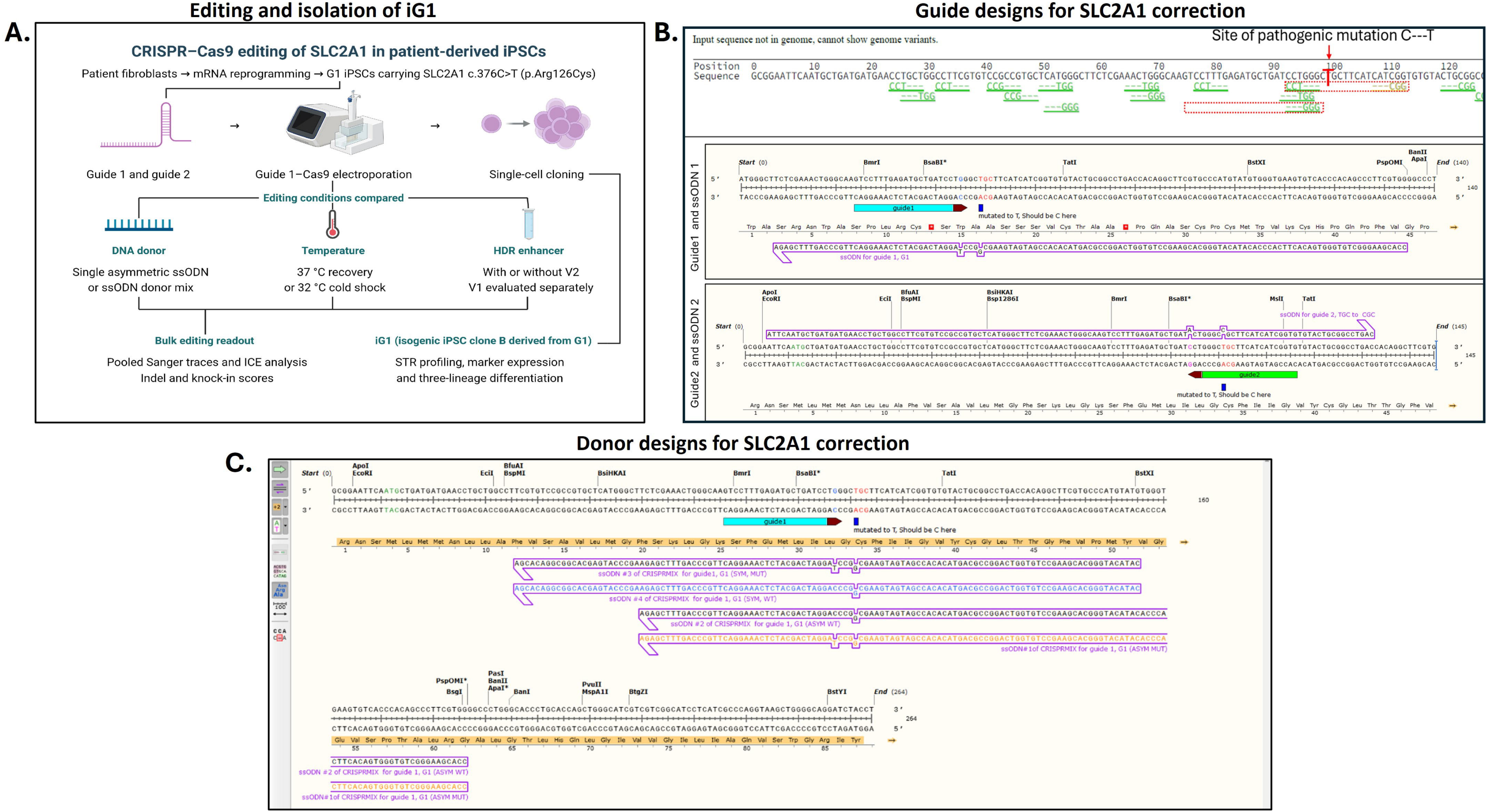
CRISPR/Cas9-mediated correction of the SLC2A1 c.376C>T mutation in patient-derived iPSCs: editing strategy, optimisation and validation. (A) Patient fibroblasts were reprogrammed to generate G1 iPSCs carrying SLC2A1 c.376C>T (p.Arg126Cys). Following a two-guide screen, guide 1 was used for Cas9 electroporation. Donor design, recovery temperature and HDR enhancer use were compared. Pooled Sanger traces were analyzed with ICE, and single-cell isolation yielded iG1 for characterization. (B) The CRISPOR view marks the variant site. The sequence maps show guides 1 and 2 and their corresponding single-stranded oligodeoxynucleotide (ssODN) donors. Coordinates refer to the displayed fragments. (C) The guide 1 map shows four donor designs with symmetric or asymmetric homology arms and a wild-type or modified protospacer adjacent motif (PAM).

### 2.5 Editing and clonal isolation

Cas9 ribonucleoproteins (RNPs) were delivered by Neon electroporation. The reported working program used a 10 µL tip and one 30 ms pulse at 1200 V. Cell recovery and viability were monitored following electroporation. Multiple conditions were evaluated to identify a balance between editing efficiency and post-electroporation cell survival. Guide 1 was selected for subsequent experiments with single-stranded oligodeoxynucleotide (ssODN) donors designed to restore the reference cytosine in the mutated iPSCs. Donor designs included symmetric and asymmetric homology arms, with either a wild-type or modified protospacer adjacent motif (PAM) to minimise re-cutting of the corrected allele (Figure 1C). Asymmetric donor design and pooled ssODN strategies have been described previously [4,9].

We compared a single asymmetric donor vs a donor mixture (named the CRISPR-mix approach), recovery at 37 °C vs a transient 32 °C cold shock, and conditions with and without Alt-R HDR Enhancer V2 (IDT technologies). Cold-shock interval was 48 hours after electroporation. Pooled edited and control Sanger traces were analyzed by Inference of CRISPR Edits (ICE) analysis [10]. Indel, predicted knockout and knock-in scores were interpreted separately.

Following editing, single cells were dispensed into individual chambers in a laminin-521-coated dish using an iota Sciences single-cell cloning platform (Oxford, UK). Chambers containing only one single cell at the time of seeding were marked using isohub (iota Sciences), and were monitored for colony formation. Expanded colonies were divided for molecular screening and banking. The selected mutation corrected, pure isogenic derivative is referred to as iG1.

### 2.6 Immunostaining and embryoid-body differentiation

G1 and iG1 cultures were stained for OCT4, NANOG and SOX2. Following embryoid-body differentiation, derivatives were stained for alpha-fetoprotein (AFP), class III beta-tubulin (TUJ1) and smooth muscle actin (SMA). DAPI was used for nuclear staining. Imaging equipment and primary antibody details are listed in Tables S1 and S2.

### 2.7 RT-qPCR

Total RNA was extracted with TRIzol [11] and reverse-transcribed using the High-Capacity cDNA Reverse Transcription Kit. TaqMan assays for NANOG, POU5F1 (OCT4), SOX2 and TBP were run with Fast Advanced Master Mix on a StepOnePlus system (Table S4). Expression was normalised to TBP and calculated relative to H9 human embryonic stem cells using 2^−^ΔΔCt. Each line contributed one biological sample, with three technical wells per gene.

### 2.8 Authentication and analysis

STR analysis for the patient fibroblasts and reprogrammed G1 line was performed by Eurofins Genomics, which compared the three submitted samples using the AmpFlSTR Identifiler Plus PCR Amplification Kit, covering 15 short tandem repeat (STR) loci and amelogenin. Technical replicates were used to summarise variation within each qPCR sample. For G1 vs iG1, this was performed by Seksjon for rettsgenetikk - slektskap og identitet, Oslo University Hospital, Norway.

## 3. Results

### 3.1 Parental genotype and baseline characterisation

Sanger sequencing of parental G1 iPSCs showed overlapping C and T peaks at SLC2A1 c.376, consistent with the heterozygous p.Arg126Cys variant (Figure S1). In the ANH-1-X preparation at passage 5, OCT4, SOX2 and NANOG staining showed higher fluorescence than the matched unstained control (Figure S5). Chromosome analysis of the parental G1 sample at passage 10 showed a 46,XY karyotype.

### 3.2 Guide screening and bulk editing

We developed a CRISPR/Cas9-HDR strategy designed to correct the heterozygous SLC2A1 variant. CRISPOR was used for guide design (https://crispor.gi.ucsc.edu/). Candidate guide RNAs were evaluated based on their position relative to the mutation and predicted editing performance (Fig. 1B). A guide positioned to enable efficient generation of a targeted DNA break together with an HDR donor containing the wild-type sequence was selected for subsequent optimisation.

Because genome editing efficiency in human iPSCs is strongly influenced by delivery and cellular recovery, we optimised the electroporation conditions before assessing the contribution of additional HDR-enhancing strategies. Different electroporation conditions were compared with respect to cell survival, recovery and targeted editing. We identified one 30 ms pulse at 1200 V as the most favourable starting condition for subsequent electroporations.

The guide 1 ICE export reported 49% indels and a 39% predicted knockout score. The guide 2 batch export contained a 0% indel score.. Guide 1 was taken forward for donor-mediated editing (Figures 1 and S3). 3.3 Optimization of HDR-enhancing conditions and post-electroporation treatment improves correction efficiency

We next evaluated whether incorporation of an HDR-enhancing treatment could increase precise correction of the SLC2A1 variant. We first evaluated a transient cold-shock treatment as a strategy to influence DNA repair following CRISPR-mediated cleavage. In this setting, we used a mixture of four ssODNs in this experiment. The temperature comparison in Figure 2A shows bulk knock-in scores of 12% at 37 °C and 19% at 32 °C.

**Figure 2.**
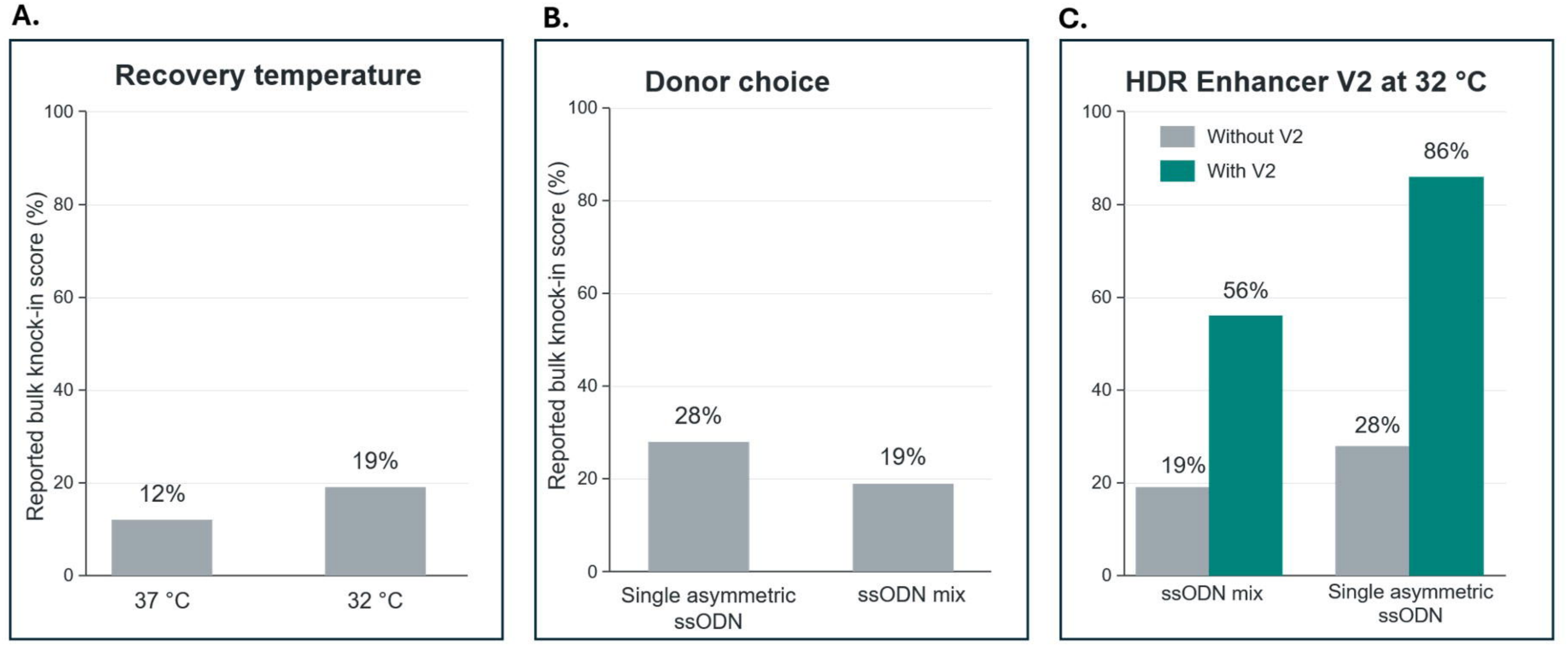
Bulk knock-in scores across editing conditions in G1 iPSCs. (A) Reported bulk knock-in scores were 12% after recovery at 37 °C and 19% at 32 °C. (B) The graph assigns 28% to the single asymmetric ssODN and 19% to the donor mix. (C) At 32 °C, the plotted scores without and with HDR Enhancer V2 are 19% and 56% for the donor mix and 28% and 86% for the single asymmetric ssODN.

We next tested the difference in efficiency if we use CRISPR mix vs single ssODN including a 48 hr recovery at 32 °C followed by 37 °C later on. We included four different repair templates (donors) in CRISPR mix approach (Figure 2A), whereas the single donor approach included a single asymmetric, PAM-mutated ssODN. The pool efficiency indicated a 28% efficiency with single ssODN (asymmetric and mutated for PAM) as compared to 19% for the CRISPR mix approach (Figure 2B)

In the next set of experiments, we evaluated the effect of commercially available HDR enhancer proteins in the presence of cold-shock. We tested both single ssODN approach and CRISPR mix approach. Initially, we tested Alt-R™ HDR Enhancer Protein from IDT (named V1 hereafter). Unfortunately, V1 was toxic to iPSCs at the suggested conc (data not shown). We next tested HDR enhancer V2 (Alt-R™ HDR Enhancer V2). At 32 °C, the plotted scores without and with HDR Enhancer V2 were 19% and 56% for the CRISPR mix donor (mixture of four ssODNs) and 28% and 86% for the single asymmetric donor (Figure 2C).

Taken together, this data clearly indicates a combination of factors like cold-shock, single asymmetric ssODN, in combination with the HDR enhancer protein V2 as the most efficient condition to enhance HDR efficiency in our experiment from 12% without these factors to 86% with all these factors included.

### 3.4 Molecular validation confirms precise correction of the pathogenic SLC2A1 variant

To confirm the genotype of the corrected clones, the genomic DNA from single cell derived pure clones was isolated and SLC2A1 target region was amplified, and sequenced. Corrected clones showed replacement of the pathogenic nucleotide with the intended wild-type sequence. A mixed peak of C and T (heterozygous mutation in original iPSCs) was replaced with a single peak of cytosine. In addition, a single peak of PAM mutation introduced in the ssODN replacing G with A was also seen. Figure 3A shows these Sanger traces for parental G1 and edited iG1 at the variant site.

**Figure 3.**
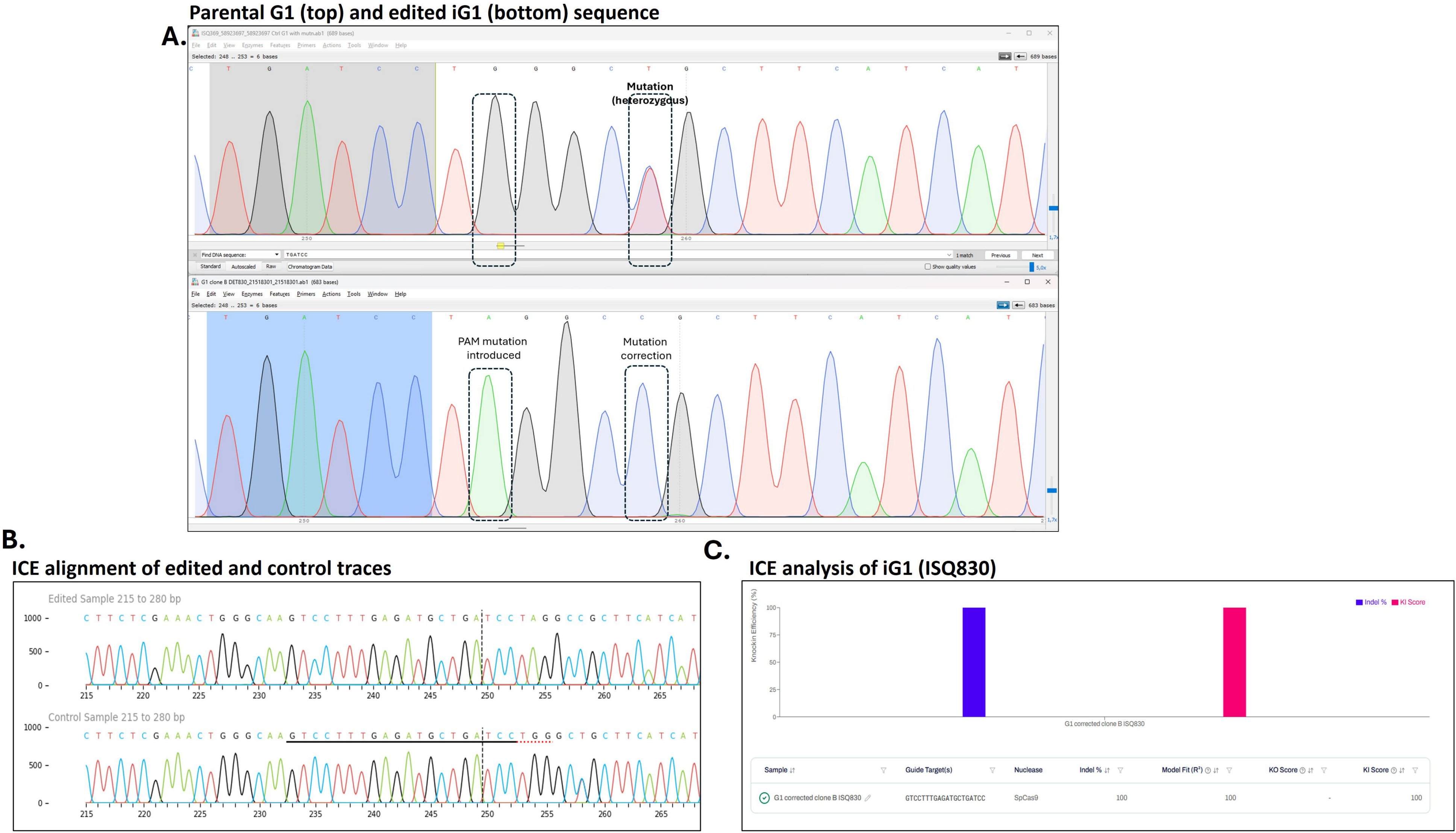
Sanger sequencing confirms correction of the SLC2A1 c.376C>T variant in iG1 iPSCs. (A) Sanger sequencing supports correction of SLC2A1 c.376C>T (p.Arg126Cys) in iG1 iPSCs. At c.376 (right boxes), parental G1 showed overlapping C and T peaks, whereas iG1 showed a single C peak, consistent with restoration of the reference base. At the nearby protospacer adjacent motif (PAM; left boxes), the G in parental G1 was replaced by A in the iG1 trace, consistent with the designed donor substitution. (B) ICE alignment of the edited sample (top) and control (bottom) across the target region. (C) ICE reported a knock-in score of 100% for the sequenced iG1 sample (ISQ830).

Together, these analyses confirmed the establishment of a corrected patient-derived iPSC clone carrying the intended genetic modification using CRISPR/Cas9-HDR workflow.

### 3.5 Characterization of G1 and iG1

G1 and iG1 were imaged on days 1 and 4 after thawing (Figure S2). Both lines showed OCT4, NANOG and SOX2 immunostaining. RT-qPCR detected all three transcripts in both lines (Figure 4). The single biological sample per line supports a descriptive comparison of marker expression. Following embryoid-body differentiation, both lines produced derivatives staining for AFP, TUJ1 and SMA (Figure 5). The images document lineage-associated staining.

**Figure 4.**
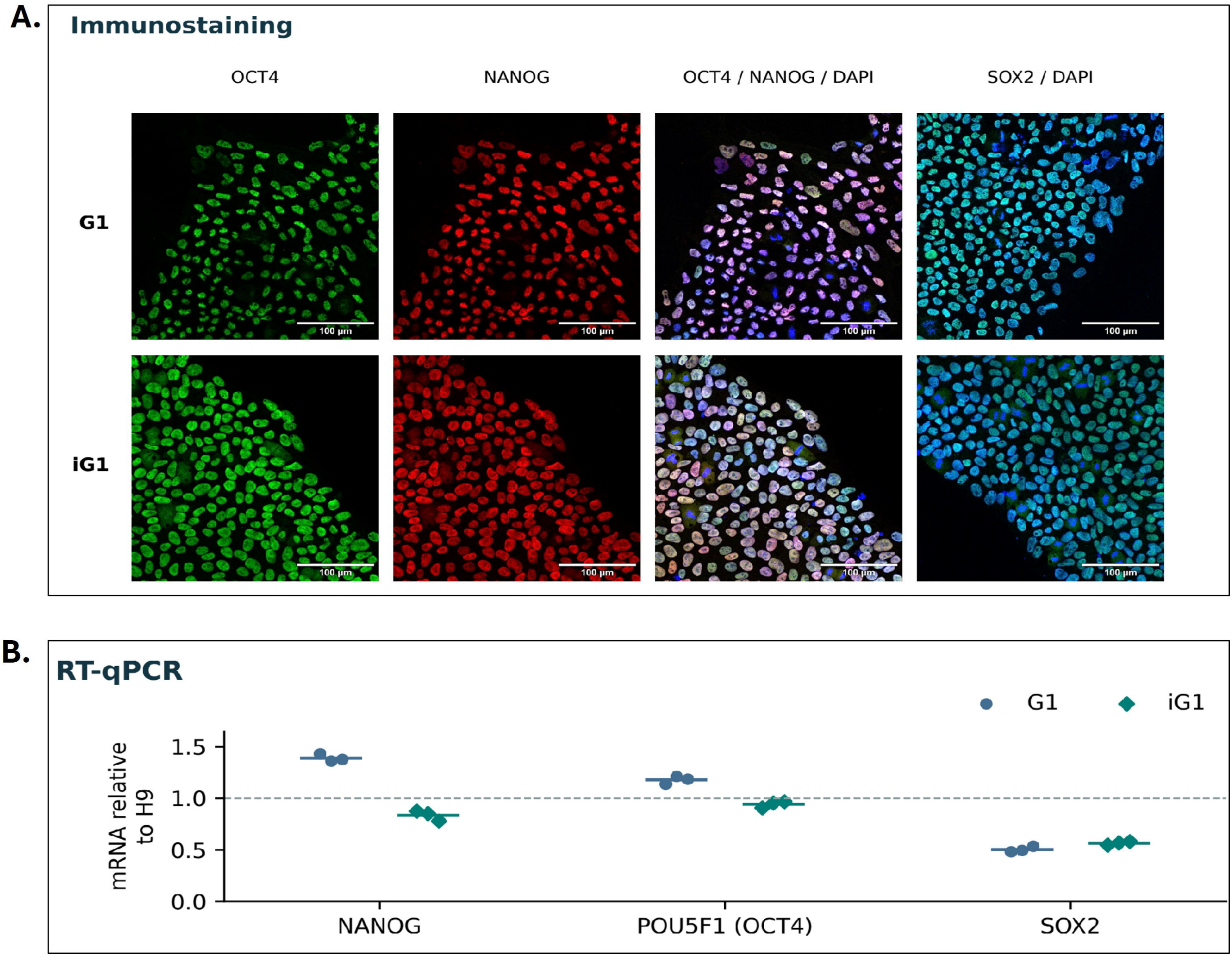
Pluripotency-associated marker expression in G1 and iG1. (A) Representative immunofluorescence images show OCT4 and NANOG with DAPI and, in a separate field, SOX2 with DAPI. Scale bars, 100 µm. (B) NANOG, POU5F1 (OCT4) and SOX2 mRNA expression was normalized to TBP and calculated relative to H9 human embryonic stem cells using the comparative Ct method. Each point represents one of three technical wells per gene from one biological sample per line. Horizontal marks show the mean of the transformed well values. The dashed line marks the H9 calibrator value of 1.

**Figure 5.**
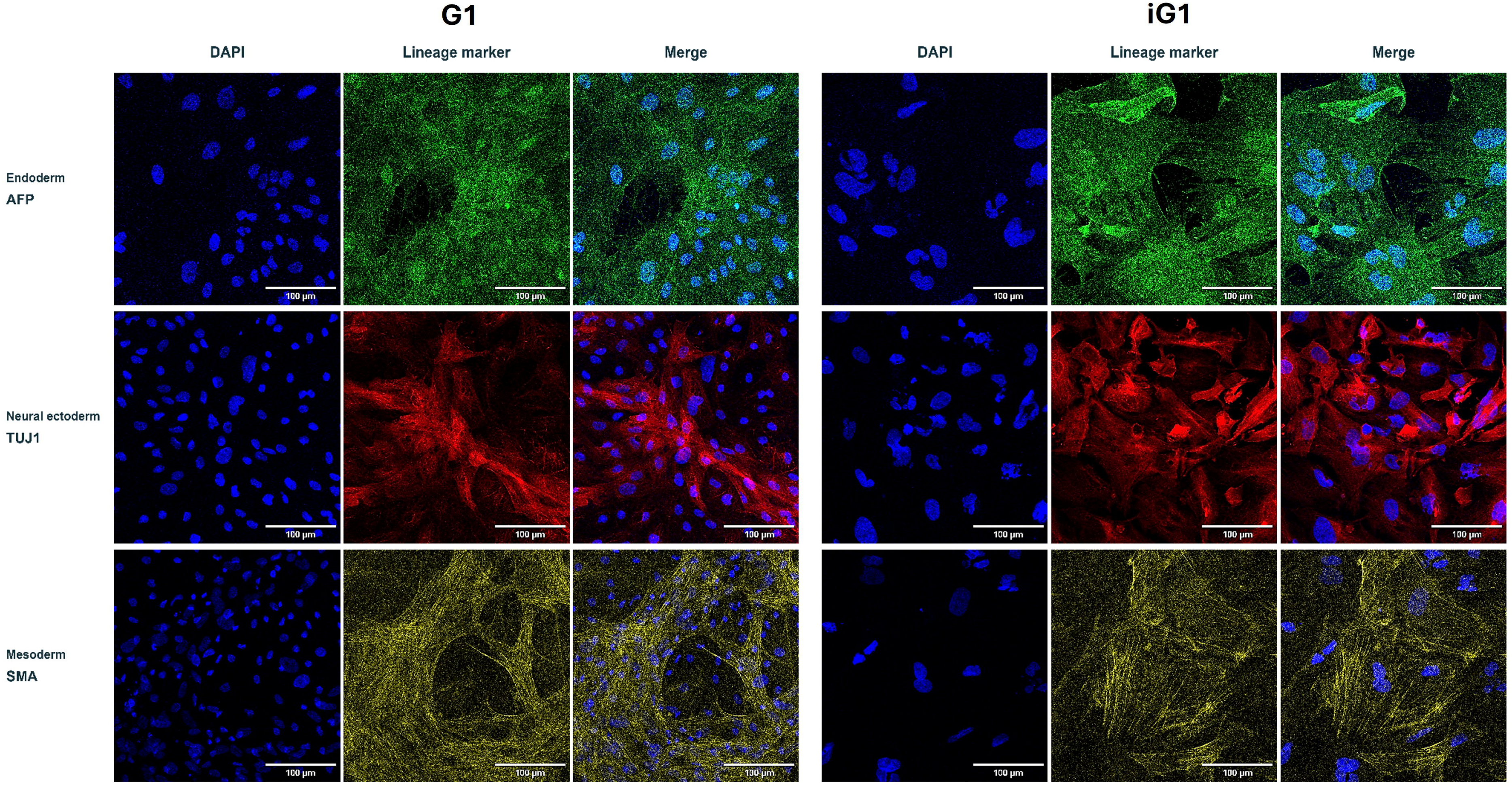
Trilineage differentiation of G1 and iG1 iPSCs. Following embryoid-body differentiation, derivatives of parental G1 (A) and isogenic iG1 (B) were stained for alpha-fetoprotein (AFP, endoderm), class III beta-tubulin (TUJ1, neural ectoderm) and smooth muscle actin (SMA, mesoderm). For each lineage, the three columns show DAPI nuclear staining, the lineage marker and the merged image. Scale bars, 100 µm. The images provide a qualitative assessment of lineage-marker expression.

Parental G1 and the banked iG1 stock matched the reference at all 15 STR loci and shared X,Y amelogenin calls (Figure S4 and Table S6). The laboratory reported iG1 under the sample name hiPSC icG1 (CL00031378).

## 4. Discussion

In this study, we established an optimized CRISPR/Cas9-HDR workflow for correction of a heterozygous pathogenic SLC2A1 variant in patient-derived human iPSCs. The overall strategy combined guide selection, optimization of electroporation, HDR enhancement, transient cold-shock treatment and optimization of the CRISPR editing mixture. Using this workflow, we achieved approximately 80% correction in the bulk edited population, followed by IOTA-based single-cell isolation and molecular validation of corrected clones. The parental G1 Sanger trace showed overlapping C and T peaks at *SLC2A1* c.376, consistent with the heterozygous p.Arg126Cys variant (Figure S1). In pooled G1 cells treated with guide 1, ICE estimated an indel frequency of 49% (Figure S3). This evidence of activity at the target site supported our choice of guide 1 for donor-mediated editing. Establishing whether the disease allele was repaired in iG1 requires sequencing that resolves both alleles in iG1 and allows comparison with parental G1.

A central challenge in genome editing of human iPSCs is achieving sufficient editing efficiency while preserving cell viability and stem-cell characteristics. High editing efficiency is particularly important when precise HDR correction is required because inefficient correction can make subsequent clonal isolation laborious and reduce the number of informative clones. Previous studies of pooled single-stranded donors [4] and transient cooling [5] in human iPSCs motivated our comparisons of donor design, recovery temperature and HDR Enhancer V2 (Figure 2). As expected, the bulk knock-in scores varied across conditions. The donor conditions varied between 12% to 86%, thus ranking combination of cold shock+single donor+HDR enhancer V2 as the most efficient one. The available comparisons also leave open whether the effect of V2 depended on temperature, and further studies are required to determine the change in efficiency in the absence of col shock. Cas9-induced DNA damage can trigger a p53-dependent response in human pluripotent cells [12]. We did not measure that response in G1, so its contribution to cell survival or clonal recovery remains unknown. Although CRISPR mix-based approaches have previously been reported to improve HDR-mediated genome editing, we observed reduced HDR efficiency under these conditions in our experimental setting, highlighting the possibility that the effectiveness of such strategies may be dependent on the specific cellular and experimental context. Different combinations/individual ssoDN comparison was out of the scope of the study and were not tried. These findings highlight the importance of empirically optimizing HDR-enhancing strategies in iPSCs, where achieving efficient precise genome correction remains particularly challenging. Importantly, the contribution and effectiveness of individual HDR-enhancing factors may vary depending on the cell type, ssODN design, and other experimental parameters, including the genome-editing strategy and delivery method.

The approximately 86% correction observed at the bulk level was particularly useful for downstream clonal isolation. Importantly, bulk correction alone does not establish a validated corrected cell line because a population-level measurement can contain a mixture of precisely corrected alleles, unmodified alleles and alternative editing products. To resolve this, IOTA-based single-cell dispensing followed by confirmation using isohub (iota sciences) allowed individual cells to be isolated and expanded before genotype confirmation. This step was therefore essential for establishing defined mutation-corrected isogenic clones rather than relying solely on bulk editing measurements.

Both G1 and iG1 stained for OCT4, SOX2 and NANOG, and RT-qPCR detected the corresponding transcripts in both lines (Figure 4). After embryoid-body differentiation, cultures from each line are stained for alpha-fetoprotein, class III beta-tubulin and smooth muscle actin (FigureS4). These findings provide qualitative evidence of derivatives representing all three germ layers, including in iG1 after single-cell isolation.

The passage-10 karyotype (46, XY) describes the parental G1 culture before editing. Post-editing STR profiling authenticated iG1 against the reference at all 15 loci (Figure S4). Cas9 editing can produce off-target changes [13] and complex alterations at the target site [14]. Sequencing both target-site alleles and assessing genomic integrity in the expanded iG1 stock would support future comparisons with G1. Whether correction restores GLUT1 transport or alters a disease-associated phenotype remains a question for functional studies.

The corrected iPSC lines generated here provide a foundation for subsequent differentiation into disease-relevant cell types and investigation of GLUT1-dependent phenotypes. In particular, differentiation toward neuronal lineages or other cell types with high glucose requirements could allow assessment of disease-associated metabolic and cellular phenotypes in a controlled isogenic system. The lines may also provide a platform for testing genetic or pharmacological approaches aimed at restoring glucose transport.

## 5. Conclusion

In conclusion, we developed a high-efficiency CRISPR/Cas9-HDR workflow for correction of a heterozygous pathogenic SLC2A1 variant in patient-derived iPSCs. Guide 1 supported editing at the SLC2A1 p.Arg126Cys locus in parental G1 iPSCs. The combination of optimized editing conditions and IOTA-based single-cell cloning enabled generation of validated corrected iPSC clones. Both G1 and the selected iG1 derivative expressed pluripotency-associated markers and generated derivatives representing all three germ layers. These genetically defined cell lines represent a useful resource for mechanistic studies of GLUT1 deficiency and for future evaluation of therapeutic strategies.

## Data availability

The data supporting the findings of this study are provided in the article and its Supplementary Information. Additional supporting data are available from the corresponding authors upon reasonable request, subject to the consent and ethical approvals governing the use of patient-derived material.

## Acknowledgements

We thank the Norwegian Core Facility for Human Pluripotent Stem Cells at Oslo University Hospital for performing immunostaining and trilineage differentiation assays on G1 and iG1 cells.

## Author contributions

R.T. conceived and led the study, jointly designed the experiments and performed the initial genome editing of G1 iPSCs with K.S. R.T. coordinated the research across participating laboratories, collected the data and wrote the original manuscript. A.F. supervised the reprogramming of patient fibroblasts to generate G1. W.P. and S.G. performed editing experiments. K.S. designed the experiment, guides and repair templates, adapted the protocol, performed the subsequent editing experiments that yielded iG1 and analysed the editing data and wrote the manuscript. A.P.C.T. prepared the cell samples for STR authentication. S.Y., A. Wredenberg and A. Wedell provided access to the patient fibroblasts, contributed clinical information and reviewed the manuscript. A.H. and K.S. secured funding and revised the manuscript.

