## Supplementary material for "A highly efficient HDR strategy enables precise CRISPR–Cas9 correction of the SLC2A1 p.Arg126Cys variant in patient-derived iPSCs from an individual with GLUT1 deficiency syndrome": Supplementary data.docx

### Figure S1. Genotyping of parental G1 iPSCs

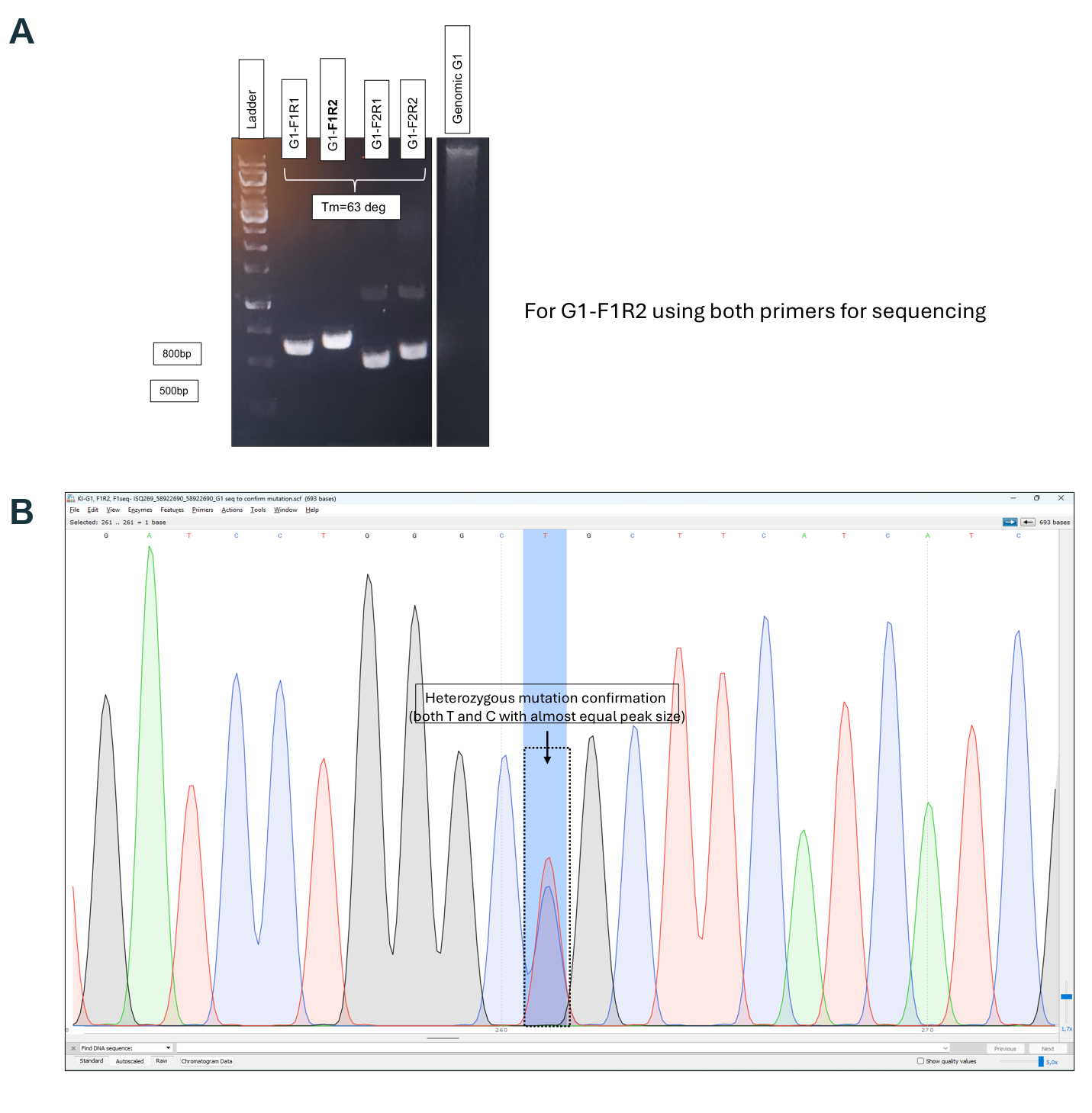

### (A) Four primer pairs were tested on G1 DNA. The G1-F1R2 amplicon was selected for PCR amplification followed by sequencing with both primers. (B) Overlapping C and T peaks at the highlighted position in the parental Sanger trace are consistent with the heterozygous SLC2A1 c.376C>T (p.Arg126Cys) variant.

### Figure S2. G1 and iG1 morphology after thawing

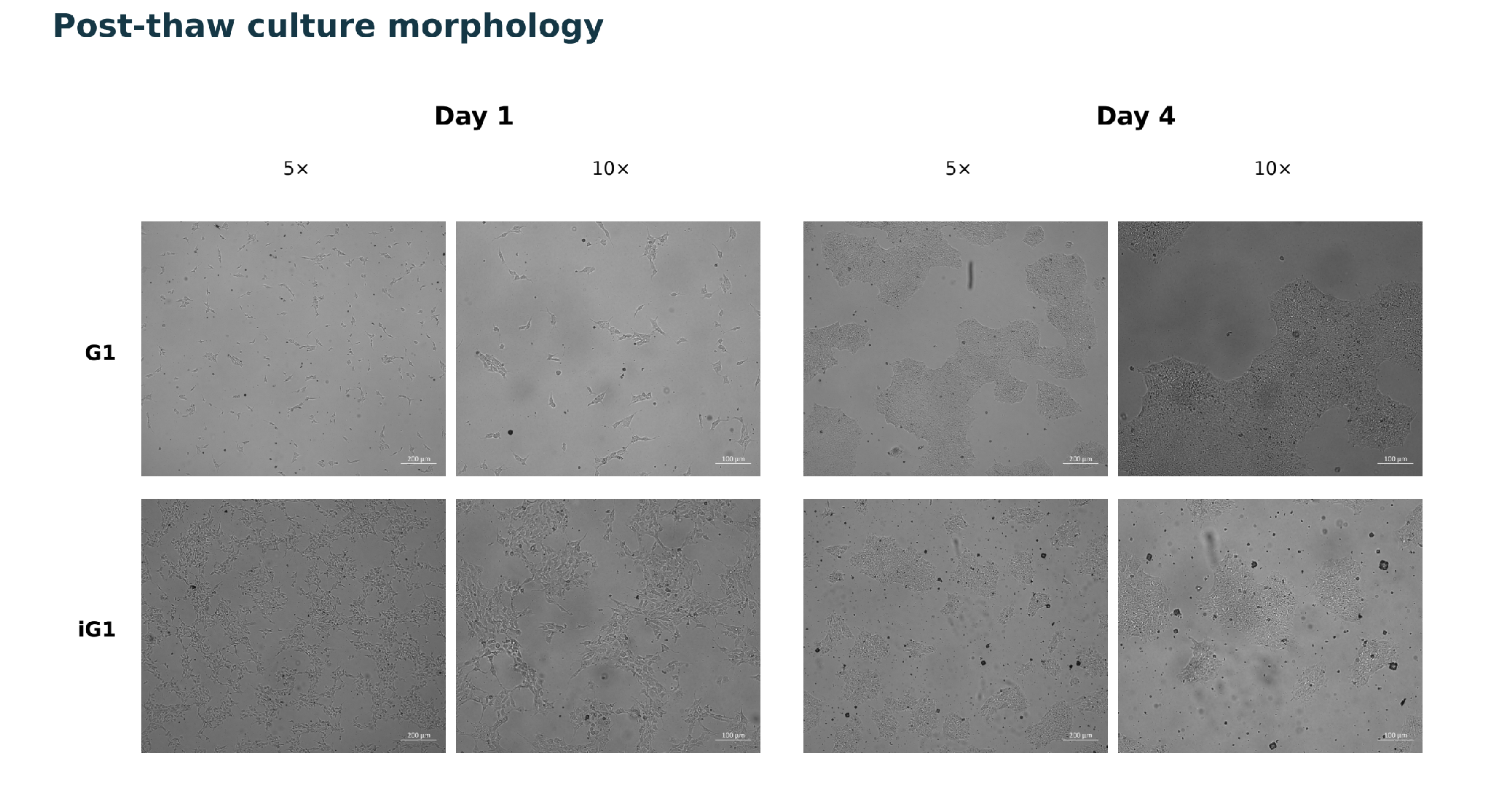

### Representative images show both lines on days 1 and 4 after thawing. The culture record documents passaging of iG1 on day 2 and G1 on day 4. The timing of day 4 imaging relative to passaging was unspecified. Scale bars, 200 µm at 5× and 100 µm at 10×.

### Figure S3. Sanger trace comparison for guide 1 and guide 2

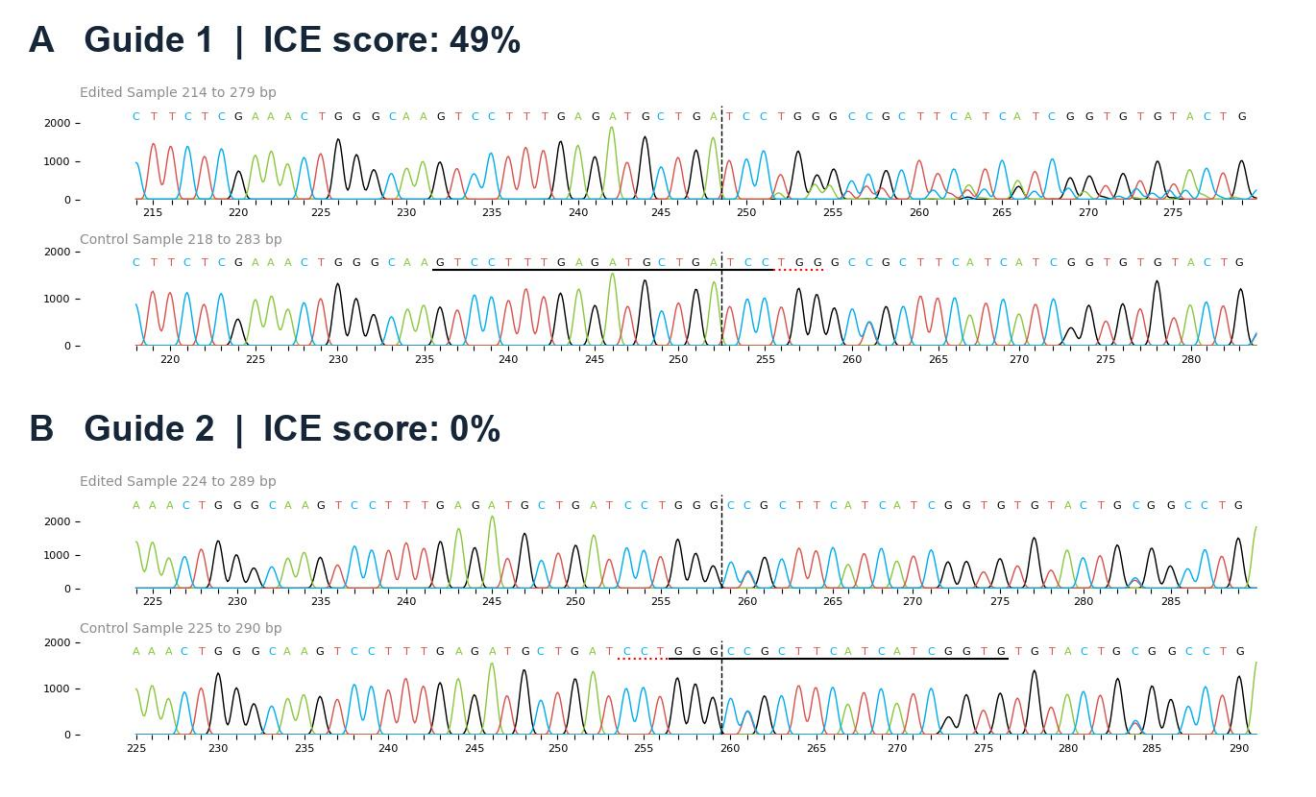

### Edited and control traces are shown for guide 1 (A) and guide 2 (B). The ICE batch export reports bulk indel scores of 49% and 0%, respectively. The guide 2 web report displays N/A, leaving its activity unresolved. These scores measure indels in the pooled cells.

### Figure S4. STR authentication of submitted cell samples

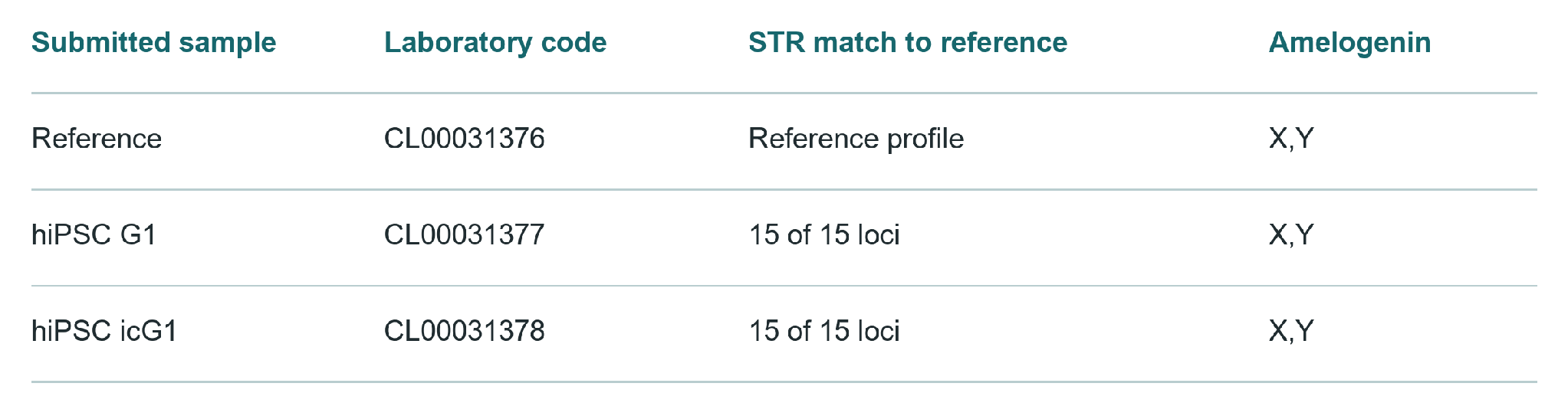

### Eurofins reported identical profiles for the reference, hiPSC G1 and hiPSC icG1 at all 15 short tandem repeat (STR) loci. All three samples had X,Y amelogenin calls. The sample names follow the laboratory report of 13 October 2026. The sample labelled hiPSC icG1 (CL00031378) is the banked iG1 stock.

### Figure S5. Colony morphology and pluripotency-marker expression in parental G1 iPSCs (ANH-1-X).

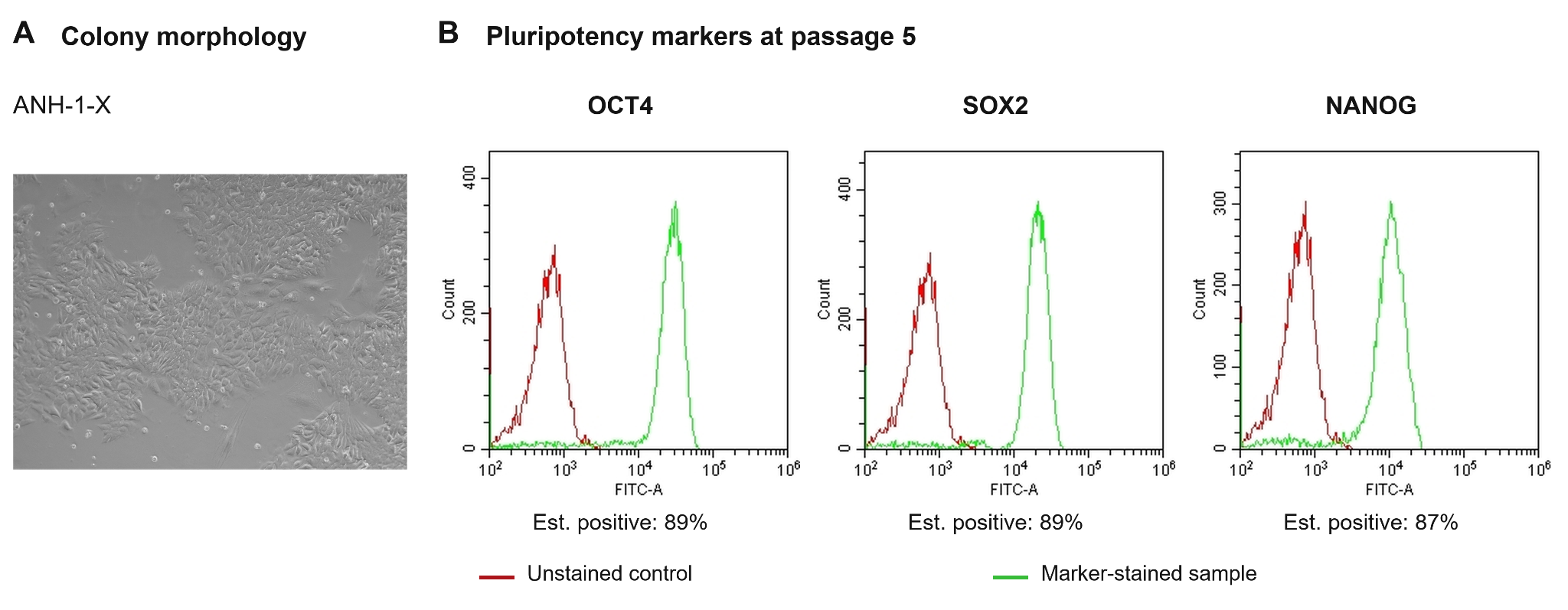

### (A) Representative image of an ANH-1-X colony. (B) Flow cytometry at passage 5. Each histogram shows a marker-stained sample (green) and its matched unstained control (red). Retrospective analysis of the original FCS files estimated that 89% of gated events were OCT4-positive, 89% were SOX2-positive and 87% were NANOG-positive. Each marker was measured in a separate tube. Positivity was defined as fluorescence above the 99th percentile of the unstained control within the P1 scatter gate reconstructed from the facility plot.

### Table S1. Materials and reagents

| Application | Materials |
| --- | --- |
| mRNA reprogramming | StemRNA-NM kit (REPROCELL 00-0076), Lipofectamine RNAiMAX, Opti-MEM |
| Culture and passaging | Laminin-521, Essential 8, Matrigel (Corning 354234), mTeSR (STEMCELL Technologies 85850), EDTA (Invitrogen 15575-038), TrypLE Select (12563-011) |
| Parental flow cytometry | BD Pharmingen staining buffer (554656), fixation/permeabilization kit (00-5523-00), 5 mL strainer tubes (352235) |
| Target-region amplification | Phire Tissue Direct kit (Thermo Fisher Scientific F170S) |
| Editing reagents | Alt-R S.p. HiFi Cas9 Nuclease V3 (IDT 1081060), Alt-R crRNA and ssODN donor oligos, Alt-R HDR Enhancer V2 (IDT 10007910), Alt-R™ HDR Enhancer Protein (IDT 10029790) |
| Clonal culture | Laminin-521, IOTA single-cell dispensing system, CloneR2 supplement (STEMCELL Technologies 100-0691, listed in the materials record) |
| RNA extraction and RT-qPCR | TRIzol, High-Capacity cDNA Reverse Transcription Kit (4368814), TaqMan Fast Advanced Master Mix (4444964) |
| Authentication | AmpFlSTR Identifiler Plus PCR Amplification Kit |

### Table S2. Marker detection reagents

| Assay | Marker | Supplier and catalogue | Working amount |
| --- | --- | --- | --- |
| Flow | OCT4 | BD Pharmingen 561628 | 1 µL/10⁵ cells |
| Flow | SOX2 | BD Pharmingen 560301 | 1 µL/10⁵ cells |
| ICC | OCT4 | Stemgent 09-0023 | 1:100 |
| ICC | SOX2 | Stemgent 09-0024 | 1:100 |
| ICC | NANOG | Sigma-Aldrich MABD24 | 1:400 |
| ICC | βIII-tubulin (TUJ1) | Sigma-Aldrich T8578 | 1:600 |
| ICC | Alpha-fetoprotein (AFP) | Thermo Fisher Scientific PA5-21004 | 1:100 |
| ICC | α-Smooth muscle actin (SMA) | Novus Biologicals NB300-978 | 1:200 |
| ICC | DAPI mounting medium | Sigma-Aldrich F6057-20ML | — |

### Table S3. Guide and donor designs

| Design | Sequence (5′–3′) | Length (nt) |
| --- | --- | --- |
| Guide 1 protospacer | GTCCTTTGAGATGCTGATCC | 20 |
| Guide 1 ssODN#1 donor (ASYM, MUT) | CCACGAAGGGCTGTGGGTGACACTTCACCCACATAC ATGGGCACGAAGCCTGTGGTCAGGCCGCAGTACACA CCGATGATGAAGCGGCCTAGGATCAGCATCTCAAAG GACTTGCCCAGTTTCGAGA | 127 |
| Guide 1 ssODN#2 donor (ASYM, WT) | CCACGAAGGGCTGTGGGTGACACTTCACCCACATAC ATGGGCACGAAGCCTGTGGTCAGGCCGCAGTACACA CCGATGATGAAGCGGCCCAGGATCAGCATCTCAAAG GACTTGCCCAGTTTCGAGA | 127 |
| Guide 1 ssODN#3 donor (SYM, MUT) | CATACATGGGCACGAAGCCTGTGGTCAGGCCGCAGT ACACACCGATGATGAAGCGGCCTAGGATCAGCATCT CAAAGGACTTGCCCAGTTTCGAGAAGCCCATGAGCA CGGCGGACACGA | 120 |
| Guide 1 symmetric donor (WT PAM) | CATACATGGGCACGAAGCCTGTGGTCAGGCCGCAGT ACACACCGATGATGAAGCGGCCCAGGATCAGCATCT CAAAGGACTTGCCCAGTTTCGAGAAGCCCATGAGCA CGGCGGACACGA | 120 |
| Guide 2 protospacer | CACCGATGATGAAGCAGCCC | 20 |
| Guide 2 ssODN donor | ATTCAATGCTGATGATGAACCTGCTGGCCTTCGTGT CCGCCGTGCTCATGGGCTTCTCGAAACTGGGCAAGT CCTTTGAGATGCTGATACTGGGCCGCTTCATCATCG GTGTGTACTGCGGCCTGAC | 127 |

### Table S4. Primer and RT-qPCR assay records

| Primer or target | Sequence (5′–3′) or assay ID | Source |
| --- | --- | --- |
| Forward Primer 1 (F1) | TTGGCCGGTAAGTAGGAGA | Laboratory primer record |
| Forward Primer 2 (F2) | GAGACTTATCTGCCTGTTCCAG | Laboratory primer record |
| Reverse Primer 1 (R1) | GTTGGAAGCCTAGAGTGAGAAG | Laboratory primer record |
| Reverse Primer 2 (R2) | AGGGTACTGTGCATAACAGC | Laboratory primer record |
| NANOG | Hs04260366_g1 | Core RT-qPCR method |
| POU5F1 | Hs00999634_s1 | Core RT-qPCR method |
| SOX2 | Hs01053049_s1 | Core RT-qPCR method |
| TBP | Hs00427620_m1 | Core RT-qPCR method |

### Table S5. Instruments and analysis tools

| Application | Instrument or software |
| --- | --- |
| Flow cytometry | Beckman Coulter CytoFLEX and CytExpert 2.3.0.84 |
| Guide design and sequence maps | CRISPOR and SnapGene |
| Electroporation | Neon Transfection System |
| Bulk sequence analysis | EditCo ICE (ICE CRISPR Analysis. 2026. EditCo Bio) |
| Single-cell isolation | IOTA single-cell dispensing platform |
| Immunofluorescence imaging | Zeiss LSM 700 and ZEN Black (2011) |
| RT-qPCR | Applied Biosystems StepOnePlus Real-Time PCR System (4376592) |

### Table S6. STR profiles of submitted samples

| Marker | Reference CL00031376 | hiPSC G1 CL00031377 | hiPSC icG1 CL00031378 |
| --- | --- | --- | --- |
| D8S1179 | 14,15 | 14,15 | 14,15 |
| D21S11 | 29,31 | 29,31 | 29,31 |
| D7S820 | 11,13 | 11,13 | 11,13 |
| CSF1PO | 11,11 | 11,11 | 11,11 |
| D3S1358 | 15,18 | 15,18 | 15,18 |
| TH01 | 7,7 | 7,7 | 7,7 |
| D13S317 | 8,8 | 8,8 | 8,8 |
| D16S539 | 10,11 | 10,11 | 10,11 |
| D2S1338 | 17,24 | 17,24 | 17,24 |
| D19S433 | 14,17 | 14,17 | 14,17 |
| vWA | 17,19 | 17,19 | 17,19 |
| TPOX | 8,9 | 8,9 | 8,9 |
| D18S51 | 14,20 | 14,20 | 14,20 |
| AMEL | X,Y | X,Y | X,Y |
| D5S818 | 12,13 | 12,13 | 12,13 |
| FGA | 22,22 | 22,22 | 22,22 |
